# Metabolic Reprogramming via Plasma Membrane Depolarization Complements Paclitaxel-induced Cytotoxicity in Triple-Negative Breast Cancer Cells

**DOI:** 10.64898/2026.12.16.774557

**Authors:** Crystal Zhang, Steffy Jullian Guyard, Ankit Pandey, Katelyn Low, Kaylee Rodriguez, Sophia Nguyen, Mekala Sundaram, Chau Tran, Madeleine J. Oudin

## Abstract

Bioelectric dysregulation is a relatively unexplored characteristic of cancer cells that may be leveraged to develop novel treatments. We have shown that changes in V_mem_, the cellular membrane potential which is regulated by ion channels, can impact triple-negative breast cancer (TNBC) cell invasion and metastasis, and that membrane-depolarizing electroceuticals which inhibit potassium channels can reduce metastasis in mouse models. Here, we find that V_mem_ depolarization augments chemotherapy-induced cytotoxicity in TNBC cells, leading to decreased cell viability and invasion. We find that V_mem_ depolarization of TNBC cells induces mitochondrial membrane depolarization and reduction of ATP production, leading to reduced ribosome biogenesis, cell cycle arrest, and apoptosis. Overall, our results suggest that targeting V_mem_ may provide a novel strategy to target metabolically vulnerable chemo-resistant cells to reduce metastasis and recurrence in TNBC.

**Funding:** We acknowledge funding from NIH DP2CA271387 and R01CA255742 to MJO.

## Introduction

Triple-negative breast cancer (TNBC) is an aggressive and highly metastatic subtype of breast cancer which accounts for 10-20% of total breast cancer cases and disproportionately affects premenopausal and African American women[1]. It is defined by a lack of estrogen receptor, progesterone receptor, and human epidermal growth factor receptor 2, which makes it untreatable by hormone-based and HER2-targeting treatments effective for other breast cancers. As a result, the standard of care for TNBC is neoadjuvant chemotherapy followed by surgical resection[2]. However, 5-year metastasis-free survival is only 70%, as 30-40% of patients experience recurrence or metastasis[3-5]. The presence of distant metastases decreases survival to 17-25 months[3, 6]. Despite ongoing clinical trials and the approval of PD-L1 inhibitors for use with chemotherapy, TNBC patient survival has only increased by a few months[7-10]. Novel therapies are needed for TNBC patients to improve outcomes[11].

A relatively unexplored characteristic of cells that could reveal novel approaches to treatment is the bioelectric state, in particular the transmembrane potential (V_mem_), which is regulated by ion channel expression, permeability, and activity, mainly driven by the flow of Na^+^, K^+^, and Cl^-^ ions[12]. All cells possess an electric potential across their plasma membranes measured as the V_mem_ and are able to generate and receive bioelectric signals[13]. Beyond action potential generation in neurons, V_mem_ has been shown to impact a range of biological activities and states in non-neuronal cells[14]. For example, distinct changes in V_mem_ are tied to cell cycle progression, with depolarization necessary for G2-M transition and hyperpolarization coupled with G1-S transition[15, 16], and disturbances in V_mem_ disrupt morphogenesis in developing embryos[17-19]. The effects of V_mem_ can be direct, resulting from physical and electrochemical changes affecting the cell membrane that accompany depolarization or hyperpolarization, or indirect, resulting from downstream signaling via canonical pathways such as GPCR signaling and ERK/MAPK pathways which can be affected by but are not fully dependent on V_mem_[20].

Cancer cells exhibit dysregulated bioelectric properties and ion channel expression and V_mem_ can facilitate cancer phenotypes through multiple mechanisms[14, 21, 22]. For instance, voltage-gated sodium channel alpha subunit expression is correlated with invasion and metastasis in breast and prostate cancer and may be driving these processes via extracellular matrix degradation, direct interaction with cytoskeletal elements such as ankyrin G[23] and dystrophin[24], or regulation of migration gene networks[25]. In addition, V_mem_ can impact MAPK signaling in neuroblastoma cells, as K-Ras membrane localization increases with reorganization of phosphatidylserine in response to V_mem_ depolarization[26]. Meanwhile, V_mem_ also impacts intracellular[Ca^2+^] and can regulate store-operated Ca^2+^ channels such as STIM1 and Orai1, whose activities are necessary for focal adhesion formation and promote migration and metastasis in cervical cancer[27, 28].

We have shown that in TNBC, K^+^ channels are primarily responsible for the establishment of V_mem_ and are highly dysregulated. In fact, 100% of TNBC patients harbor gain of function or gene amplification mutations in at least one K^+^ channel gene and TNBC tissue has higher mRNA expression of K^+^ channels than healthy breast tissue. K^+^ channel dysregulation was more severe than Na^+^ or Cl^-^ channel dysregulation, and more severe in TNBC compared with receptor-positive breast cancers[29]. We also showed that K^+^-driven hyperpolarization of TNBC cells drives tumor cell invasion, tumor growth, and metastasis, suggesting that targeting the bioelectric state of tumor cells could provide novel therapeutic approaches for TNBC. Fortunately, drugs that target the bioelectric state already exist; many K^+^ channel targeting drugs have been developed and used for non-cancer indications, and repurposing these drugs for cancer treatment would be a fast and cost-effective way to improve treatment. The ReDO project, which tracks FDA-approved drugs whose use correlates with positive cancer outcomes, lists 40 drugs which affect ion channel function, and 31 specifically affecting K^+^ channels[30]. We have demonstrated that at least one of these electroceutical candidates has potential for reducing TNBC progression and metastasis. In previous work, we identified several K^+^-targeting drugs that induced depolarization of tumor cells, namely amiodarone, 4-aminopyridine, and imipramine and found that amiodarone decreases TNBC cell invasion *in vitro,* and reduces metastasis *in vivo* when administered individually in a TNBC mouse model[29]. However, addition of an electroceutical element to TNBC treatment is most likely to occur in combination with standard-of-care chemotherapy, and it is therefore important to determine the efficacy of treatment combination. In this study, we find that V_mem_-depolarizing treatments can augment the effects of standard-of-care chemotherapy in TNBC cells through metabolic reprogramming, expanding our understanding of the role of V_mem_ in cancer cells and revealing a novel treatment approach that targets bioelectric dysregulation in cancer and chemoresistant cell populations.

## Results

### V_mem_ depolarization augments chemotherapy-induced cytotoxicity in TNBC cells

To assess whether modulation of V_mem_ could impact the response of TNBC cells to commonly administered chemotherapy agents, we used distinct strategies to depolarize and hyperpolarize V_mem_ and assessed cell viability in combination with standard of care chemotherapy. Stable V_mem_ hyperpolarization was achieved via genetic overexpression of constitutively active potassium channels Kir2.1 or Kv1.5 fused with GFP in MDA-MB-231 cells as described previously[31], or with treatment of cells with the potassium channel activator nicorandil, which we confirmed induced V_mem_ hyperpolarization by DiBAC, a membrane dye whose intensity correlates with changes in V_mem_ measured by patch clamp[32], [33] (Fig. S1d). Neither V_mem_ hyperpolarization via potassium channel overexpression nor nicorandil treatment affected cell viability in response to paclitaxel or doxorubicin in MDA-MB-231 cells (Fig. 1a, b). Stable V_mem_ depolarization was achieved via treatment with isosmotic extracellular solutions with increasing [K^+^]:[Na^+^] as described previously[32] (with C1 containing physiological ion concentrations and C5 having the highest [K^+^]:[Na^+^]), or with potassium channel inhibitors amiodarone, 4-aminopyridine, or imipramine (Fig. S1a, b, c). V_mem_ depolarizing conditions reduced cell viability in a concentration-dependent manner and further decreased cell viability when treated with either doxorubicin or paclitaxel (Fig. 1c, d). These data suggest that V_mem_ depolarization, but not hyperpolarization, has cytotoxic effects in TNBC cells, especially when combined with chemotherapy.

**Figure 1.**
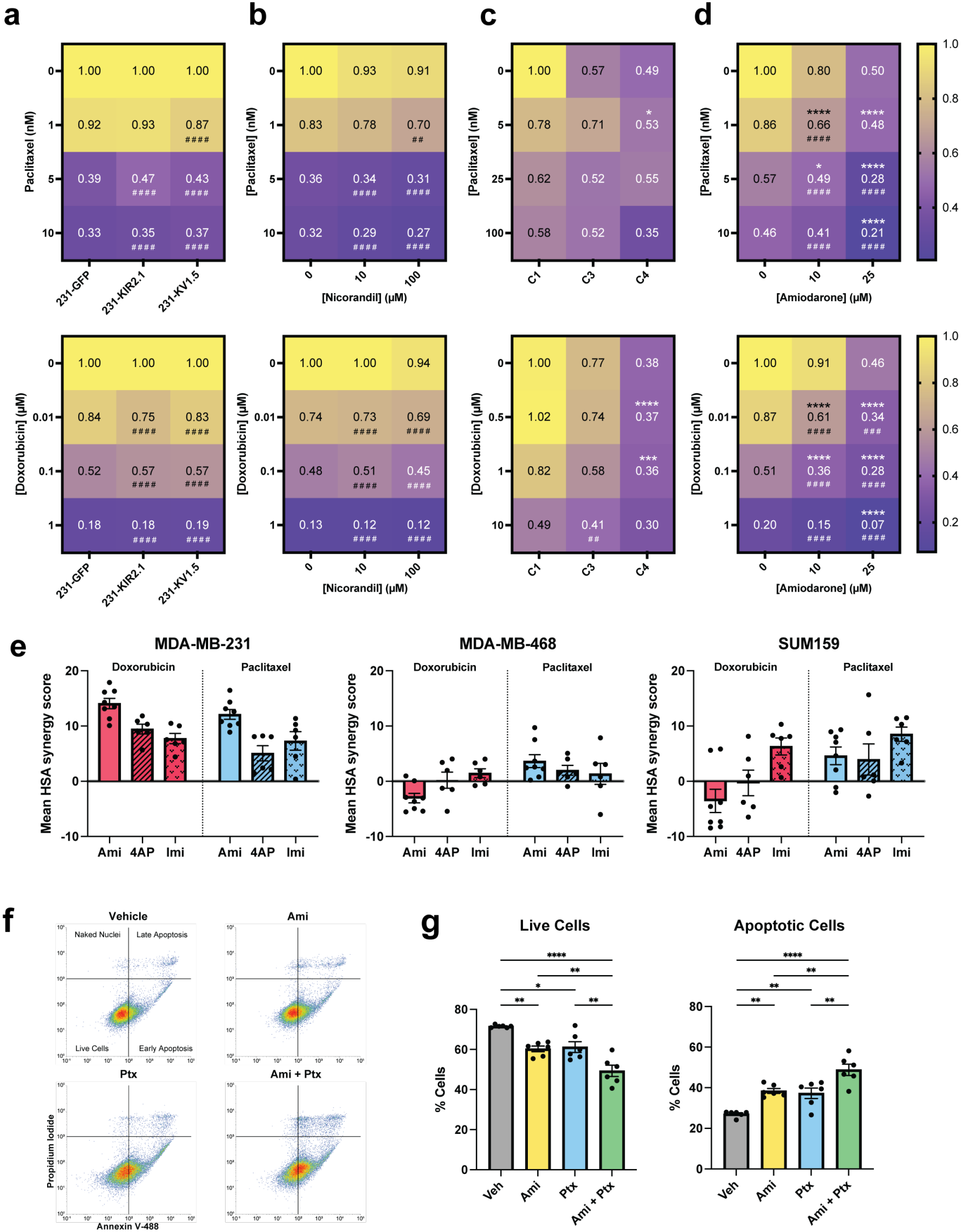
Effects of RMP depolarizing and hyperpolarizing treatments on chemotherapy-induced cytotoxicity. Viability curves of MDA-MB-231 cells treated with increasing concentrations of paclitaxel and doxorubicin, combined with stable overexpression of GFP, Kir2.1-GFP, or Kv1.5-GFP (a), increasing doses of Nicorandil (b), isosmotic extracellular solutions with increasing [K+]:[Na+] (c), and increasing doses of amiodarone (d). Significance between baseline RMP and RMP-modulated condition of equivalent chemotherapy treatments in denoted with *, significant between vehicle and chemotherapy treated condition with equivalent RMP is denoted with #. (e) Mean HSA synergy scores across 6 dose combinations of amiodarone, 4AP, or imipramine with doxorubicin or paclitaxel in 3 TNBC cell lines. Representative flow cytometry plots (f) and quantified percentage of live and apoptotic cells (g) treated with vehicle, amiodarone, paclitaxel, or combined treatment measured with Annexin V staining. Data are pooled from 6 biological replicates and represented as mean ± SEM. Significance was determined using a one-way ANOVA with Šídák’s multiple comparisons test (*p < 0.05, **p < 0.01, ***p < 0.001, ****p < 0.0001).

Next, we calculated the highest single agent (HSA) synergy scores for multiple dose combinations of amiodarone and one of four major chemotherapy agents: doxorubicin, paclitaxel, cisplatin, and phosphoramide mustard (active metabolite of cyclophosphamide) in three TNBC cell lines (MDA-MB-231, MDA-MB-468, and SUM159). While synergy trends between amiodarone and doxorubicin, cisplatin, or phosphoramide mustard were variable between cell lines, paclitaxel consistently showed positive synergy (Fig. S2). Upon testing multiple depolarizing drugs, we found that paclitaxel synergized positively with three (amiodarone, 4-aminoypridine, and imipramine) in all three cell lines (Fig. 1e). Decreased cell viability in cells treated with V_mem_ - depolarizing agents combined with paclitaxel was confirmed to be the result of increased apoptosis, which was measured via Annexin V staining and flow cytometry. Less live cells and more cells in both early and late stages of apoptosis were observed after 24 hours of treatment with amiodarone and paclitaxel, with the cotreatment condition leading to significantly more death than with each drug alone (Fig. 1f, g). Increased apoptosis following treatment of MDA-MB-231 cells with 4-aminopyridine, as well as amiodarone treatment in SUM159 cells, was also observed (Fig. S3b, c). Overall, these results show that depolarization, but not hyperpolarization, can synergize positively with paclitaxel to reduce viability in TNBC cells, and that it is doing so by inducing apoptosis.

### Paclitaxel and depolarizing agents have additive effects on V_mem_

We then investigated if effects on cell viability were driven by synergistic changes in the RMP. We measured the relative V_mem_ of TNBC cells after treatment with chemotherapy (paclitaxel or doxorubicin), depolarizing agents, or a combination using DiBAC4(3). In MDA-MB-231 cells, paclitaxel treatment depolarized V_mem_, consistent with findings by others[34], while doxorubicin treatment hyperpolarized V_mem_. In the SUM159 cell line, paclitaxel had a similar effect, while doxorubicin did not appear to impact RMP (Fig. 2a). When amiodarone was combined with paclitaxel in MDA-MB-231, the resulting V_mem_ depolarization was significantly greater than with either agent alone, a result that was reproduced in SUM159 cells (Fig. 3b, c) and in both cell lines using 4-aminopyridine as a depolarizing agent (Fig. 3d). When a depolarizing agent was added to cells treated with doxorubicin, the hyperpolarizing and depolarizing effects negated each other, resulting in V_mem_ close to baseline (Fig. S4). These results show that paclitaxel has a mild V_mem_-depolarizing effect in TNBC cells, which is further increased with addition of an V_mem_-depolarizing agent, while doxorubicin has the opposite effect, the extent of which varies between cell lines and which may contribute to the variable synergy between doxorubicin and depolarizing agents in different TNBC cell lines. For this reason, we continued investigating the more promising combination of depolarizing drugs with paclitaxel.

**Figure 2.**
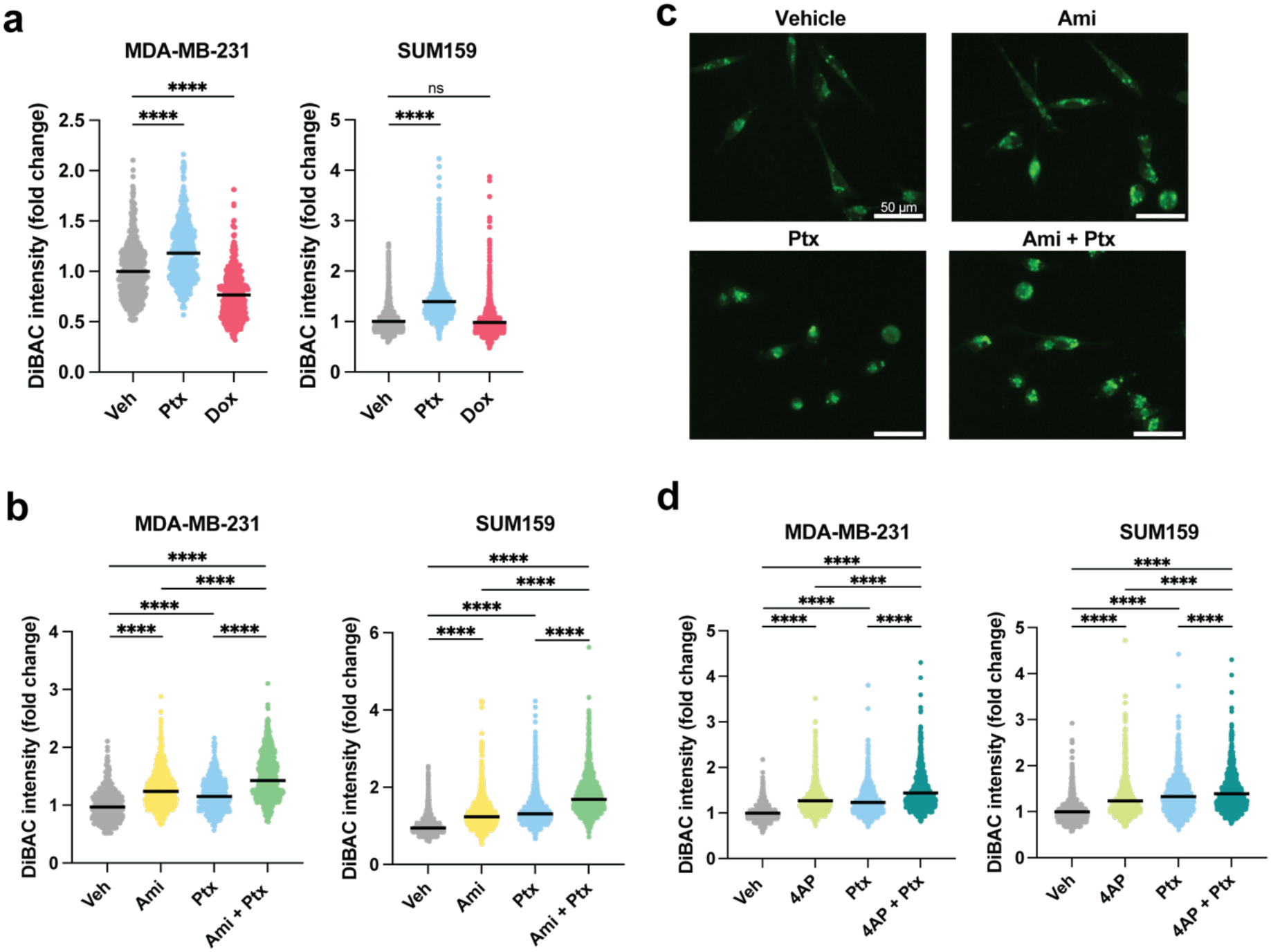
Individual Effects on RMP of Chemotherapy Drugs and KCN Inhibitors are Compounded in Combined Treatment. (a) Relative RMP measured by DiBAC intensity of MDA-MB-231 cells and SUM-159 cells treated with vehicle, doxorubicin, or paclitaxel (n ≥ 192 cells/group for statistical analysis). (b) Representative DiBAC images and (c) quantification of MDA-MB-231 and SUM-159 cells treated with individual and combined treatments of amiodarone and either paclitaxel or doxorubicin (n ≥ 400 cells/group for statistical analysis). (d) Relative RMP of MDA-MB-231 cells treated with individual or combined treatments of 4-aminopyridine and either paclitaxel or doxorubicin (n ≥ 158 cells/group for statistical analysis.) Data are pooled from 3 biological replicates and represented as mean ± SEM. Significance was determined using a one-way ANOVA with Šídák’s multiple comparisons test (*p < 0.05, **p < 0.01, ***p < 0.001, ****p < 0.0001).

**Figure 3.**
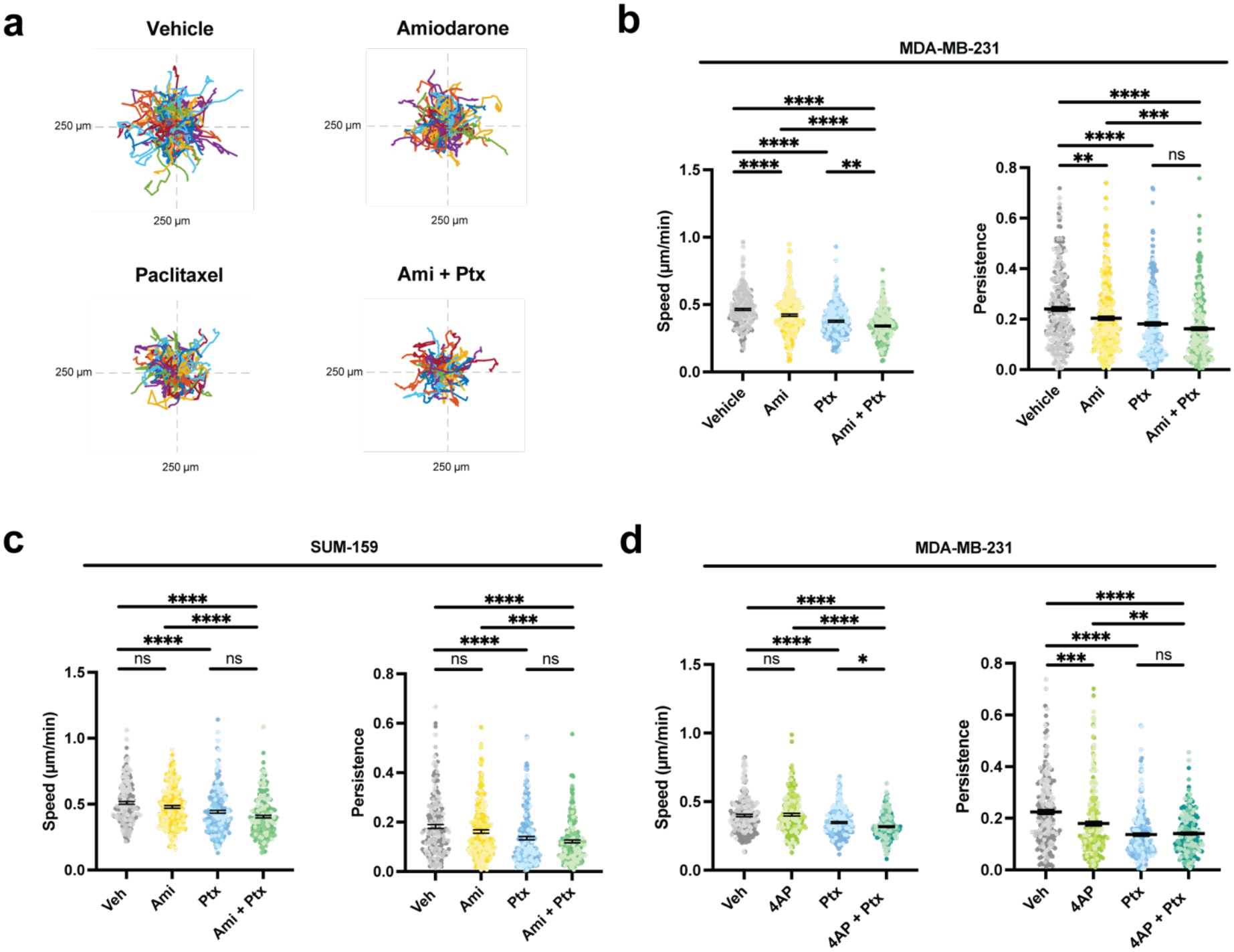
Depolarizing drugs further reduce TNBC cell invasion. (a) Speed and persistence and (b) representative roseplots of cell trajectories of MDA-MB-231 and cells upon treatment with amiodarone, paclitaxel, or combination treatment (n ≥ 150 cells/group for statistical analysis). (c) Invasion speed and persistence of SUM159 cells treated with amiodarone, paclitaxel, or combination treatment (n ≥ 150 cells/group for statistical analysis). (d) Invasion speed and persistence of MDA-MB-231 cells treated with 4-aminopyridine, paclitaxel, or combination treatment (n ≥ 200 cells/group for statistical analysis). Data are pooled from 3 biological replicates and represented as mean ± SEM. Significance was determined using a one-way ANOVA with Šídák’s multiple comparisons test (*p < 0.05, **p < 0.01, ***p < 0.001, ****p < 0.0001).

### V_mem_ depolarization further reduces invasion in paclitaxel-treated TNBC cells

Given that tumor cell invasion supports tumor growth, local invasion and metastasis[35], we next investigated the effect of the combination of paclitaxel and V_mem_-depolarizing drugs on tumor cell invasion speed and persistence, predictive metrics for metastatic potential[36]. Amiodarone alone reduced both cell speed and persistence in MDA-MB-231 cells, as did paclitaxel, consistent with previous findings[31]. When amiodarone and paclitaxel were combined, an even greater reduction in speed and persistence was observed (Fig. 3a, b). In SUM159 cells, a combination of amiodarone and paclitaxel also caused a significant reduction in speed and persistence (Fig. 2c), and an alternative depolarizing drug 4-aminopyridine had similar effects as well (Fig. 2d). These results demonstrate that the combination of depolarizing agents and paclitaxel can further reduce tumor cell 3D invasion.

### Depolarizing agents induce large-scale transcriptional changes in TNBC cells

We next aimed to understand the mechanism by which depolarizing agents and paclitaxel cooperate to induce increased cell death and decreased tumor cell invasion. We performed RNA sequencing of cells treated with amiodarone, paclitaxel, combination treatment, or vehicle. 3D principal components analysis shows distinct transcriptomes between amiodarone, paclitaxel, and co-treated cells in comparison with vehicle. As expected, gene set enrichment analysis (GSEA) revealed DNA replication and mitosis to be suppressed in paclitaxel-treated cells, consistent with its known mechanism-of-action and previous findings (Fig. S5a, b). Interestingly, the top dysregulated pathway in amiodarone-treated cells was ribosome biogenesis, which was significantly suppressed in addition to regulation of translation (Fig. 4d). Meanwhile, many of the most upregulated pathways by amiodarone were related to metabolism including autophagy, alcohol and cholesterol metabolism, and hypoxia response. Overall, these GSEA results point toward a global metabolic shift in cells with depolarized V_mem_. These pathways were also found to be dysregulated in cells treated with both paclitaxel and amiodarone in comparison to cells treated with only paclitaxel (Fig. 4e), suggesting that a depolarization-associated transcriptional program is being activated in addition to the effects of paclitaxel.

**Figure 4.**
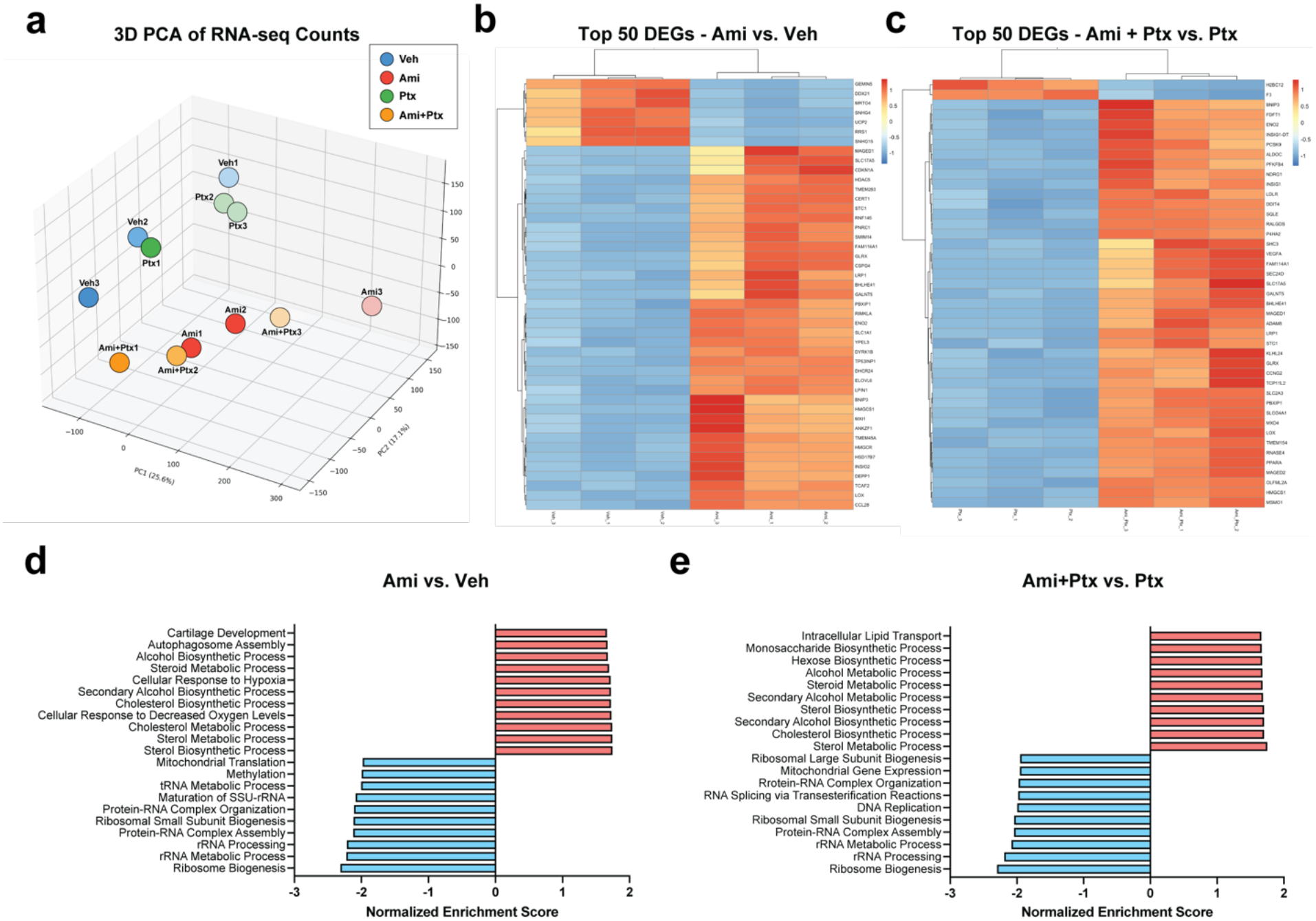
RNA-seq analysis reveals altered transcriptome upon amiodarone treatment. (a) 3D principle components analysis of transcript counts between vehicle, amiodarone, paclitaxel, and combined treatment conditions. Top 50 differentially expressed genes (DEGs) between (b) amiodarone vs. vehicle and (c) combination treatment vs. individual paclitaxel treatments. Top ten activated and suppressed gene categories determined by gene set enrichment analysis (GSEA) of DEGs in (d) amiodarone vs. vehicle and (e) combination treatment vs. individual paclitaxel treatment conditions.

### Depolarization induces cell cycle arrest and quiescence in TNBC cells

In the amiodarone-treated cells, we also saw dysregulation of multiple cell cycle-related genes and pathways suggesting that depolarization interrupts cell cycle progression. p21 (CDKN1A), an inhibitor of cyclin-dependent kinases and major cell cycle regulator, was the third most upregulated gene in our list of differentially expressed genes between the vehicle and amiodarone-treated condition (Fig. 4b). GSEA revealed Positive Regulation of Mitotic Cell Cycle Phase Transition to be a significantly downregulated pathway in amiodarone-treated cells (Fig. 5a). Given that paclitaxel induces cell death by inducing G2/M arrest, we hypothesized that depolarization could be contributing to further enhance cell death. To assess potential changes in cell cycle stage distribution on a phenotypic level, we performed propidium iodide staining followed by flow cytometry in MDA-MB-231 cells treated with amiodarone, paclitaxel, cotreatment, or vehicle. As expected, paclitaxel treatment resulted in an accumulation of cells with 4n DNA content, however the addition of amiodarone had no additional effect on the proportion of cells in G2/M (Fig 5c). Interestingly, we saw an increase in the proportion of cells with 2n DNA content in the amiodarone-treated condition (Fig. 5b, c), which we also observed in SUM159 cells, as well as in MDA-MB-231 cells treated with 4-aminopyridine (Fig. S6), indicating that cells treated with V_mem_ depolarizing agents were also arrested, but in G0 or G1 as opposed to M phase. To clarify whether this depolarization-induced arrest was in G0 or G1, we stained for Ki67, a marker of cells undergoing active proliferation which includes cells in G1, S, G2, or M phase. We saw a greater proportion of Ki67 positive cells in the paclitaxel condition, again reflective of a large population of cells arrested in M phase. Meanwhile, amiodarone-treated cells showed a lower proportion of Ki67-positive cells (Fig. 5d, e), corresponding to more cells in G0. These results show that V_mem_ depolarization interrupts cell cycle progression and induces quiescence.

**Figure 5.**
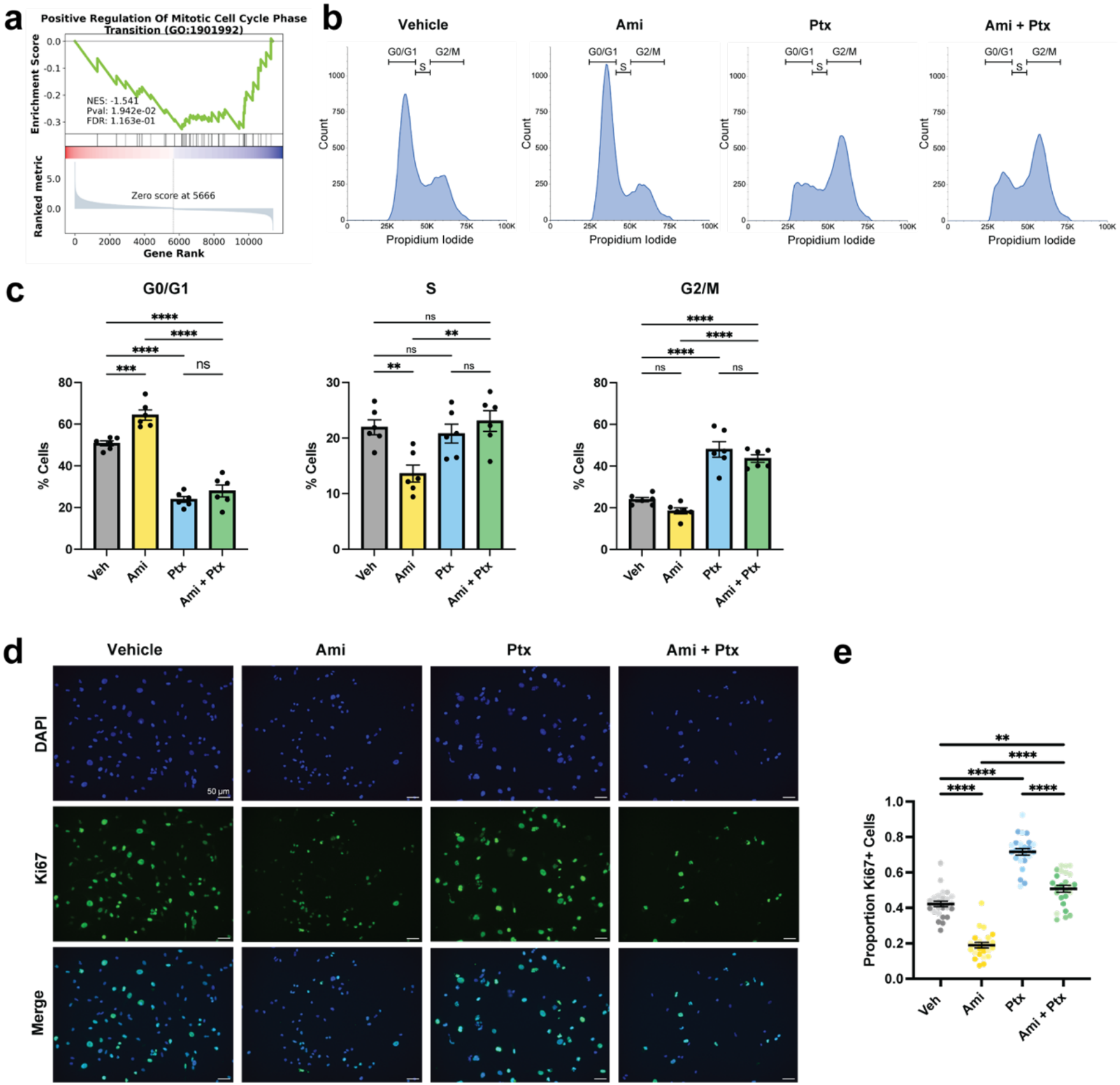
Depolarizing drugs induce cell cycle arrest in G0. (a) Running score plot of genes in Positive Regulation of Mitotic Cell Cycle Phase Transition GO term in amiodarone-treated cells compared to vehicle condition. (b) Representative histograms of propidium-iodide stained MDA-MB-231 cells treated with vehicle, amiodarone, paclitaxel, and combination. (c) Percentage of cells in G0/G1, S, and G2/M phase determined by propidium iodide staining (n = 6 biological replicates for statistical analysis). (d) Representative images and (e) quantification of KI67 staining in cells treated with vehicle, amiodarone, paclitaxel, or combination treatment for 24 hours (n = 24 images per condition for statistical analysis). Data are represented as mean ± SEM. Significance was determined using a one-way ANOVA with Šídák’s multiple comparisons test (*p < 0.05, **p < 0.01, ***p < 0.001, ****p < 0.0001).

### Sustained V_mem_ depolarization results in metabolic reprogramming in TNBC cells

The GSEA results of our RNA-seq comparing amiodarone-treated cells to vehicle-treated cells showed severe dysregulation across multiple metabolic pathways. Interestingly, GSEA of previously acquired RNA-seq data comparing hyperpolarized KCN-overexpressing cells to control cells also reveal opposite dysregulation of many of the same metabolic pathways, including hypoxia, autophagy, and response to monosaccharide and carbohydrate availability[29] (Fig. S7). To better characterize the metabolic shift occurring in cells with depolarized V_mem_, we first looked at mitochondrial membrane potential (ΔΨ_M_), which is known to be dependent on intracellular potassium concentration[37-39], and can disturb the cellular energy balance when reduced[40]. We found that both amiodarone and amiodarone-paclitaxel cotreated MDA-MB-231 cells had greatly reduced ΔΨ_M_ upon treatment 24 hours post treatment, while paclitaxel had no effect (Fig. 6a). Because amiodarone has been shown to exhibit off-target effects at high concentrations (5 times the concentration used in our study) due to mitochondrial buildup and toxicity[41], we also used an alternative depolarizing drug, imipramine, and [K^+^]:[Na^+^] ionic solutions C3 and C5 as alternative depolarizing conditions. We saw significantly reduced ΔΨ_M_ in cells treated imipramine and with C5 for 24 hours (Fig. 6b, c), confirming that V_mem_ depolarization leads to ΔΨ_M_ reduction.

**Figure 6.**
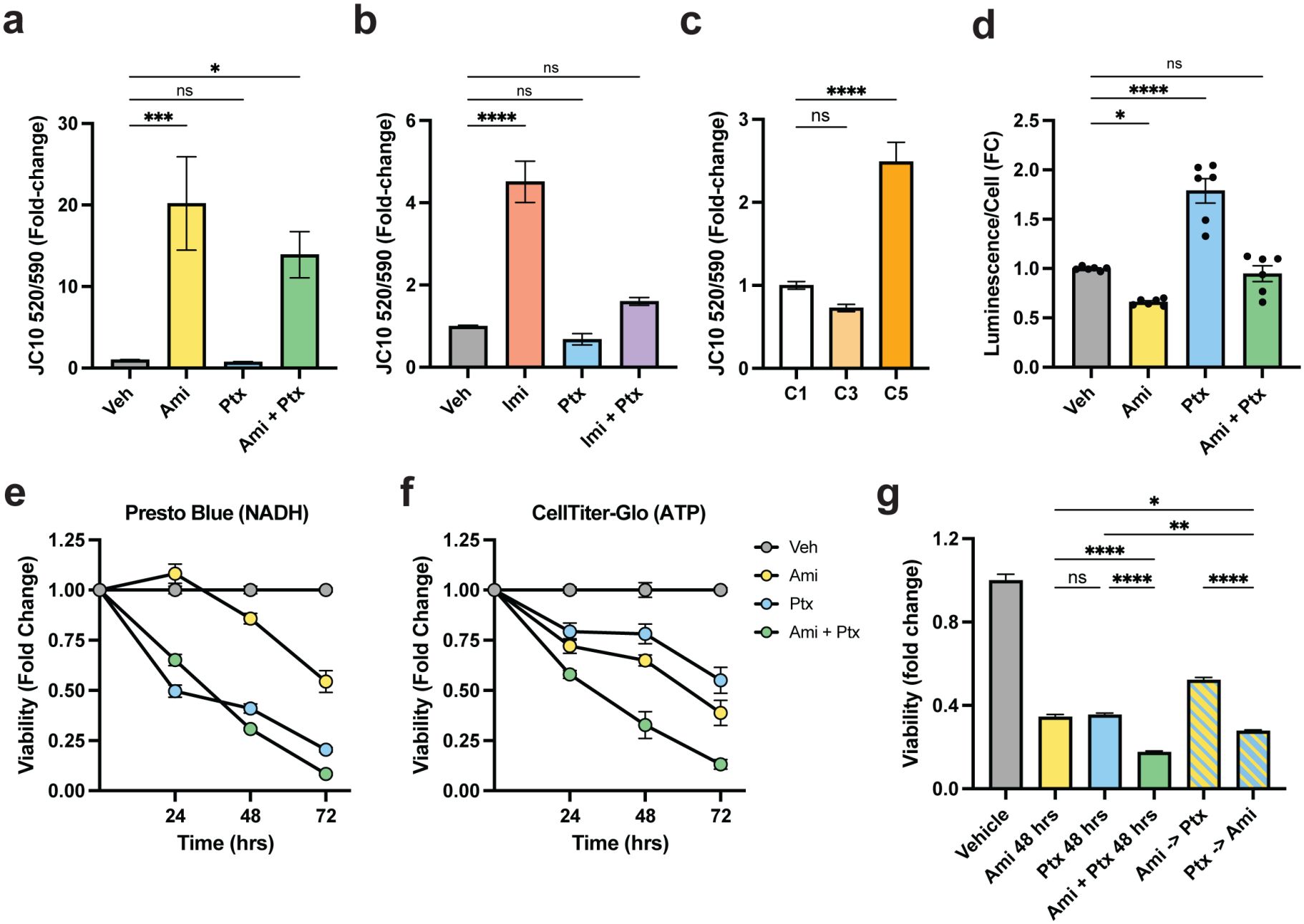
Depolarizing treatments reduce ΔΨ_M_ and alter cellular energetics. Mitochondrial membrane potential (ΔΨ_M_) of MDA-MB-231 cells treated with (a) amiodarone, paclitaxel, combination, or vehicle, (b) imipramine, paclitaxel, combination, or vehicle, and (c) isosmotic extracellular solutions C1, C3, and C5 measured via JC-10 dye. (n = 9 biological replicates for statistical analysis). (d) Intracellular ATP levels per cell in MDA-MB-231 cells treated with amiodarone, paclitaxel, combination treatment, or vehicle measured via CellTiter-Glo viability assay normalized for cell count with DAPI staining. (n = 6 biological replicates for statistical analysis). Viability time course of MDA-MB-231 cells treated with amiodarone, paclitaxel, combination, or vehicle via (e) Presto blue or (f) CellTiter-Glo viability assays. (n = 6 biological replicates for statistical analysis). (g) Viability of MDA-MB-231 cells receiving individual, combination, or ordered treatment of amiodarone and paclitaxel measured by Presto Blue viability assay. (n = 6 biological replicates for statistical analysis. Data are represented as mean ± SEM. Significance was determined using a one-way ANOVA with Šídák’s multiple comparisons test (*p < 0.05, **p < 0.01, ***p < 0.001, ****p < 0.0001).

We hypothesized that reduction of ΔΨ_M_ leads to reduced efficiency and downregulation of oxidative phosphorylation and an overall reduction in cellular ATP. Insufficient ATP likely leads to downregulation of ribosome biogenesis as seen in our GSEA, as it is one of the most energetically expensive processes in the cell[42, 43] and there are well characterized mechanisms that link ATP levels to regulation of ribosome biogenesis via AMPK/mTOR signaling[44, 45]. Measurement of ATP levels normalized to cell number via CellTiter-Glo showed significantly reduced ATP levels in amiodarone-treated cells (Fig. 6d). Additionally, we found that the reported cell viability of MDA-MB-231 cells treated with amiodarone or paclitaxel differed depending on the metabolite measured. Presto Blue, which detects NADH, reported that amiodarone had increased viability at 24 hours, and was only moderately toxic at 72 hours (Fig. 6e). However, CellTiter-Glo, which detects cellular ATP levels reported that amiodarone reduced viability even more than paclitaxel after 24 hours (Fig. 6f). This supports a model in which complimentary NADH buildup with reduced oxidative phosphorylation results in less ATP production in amiodarone-treated cells and highlights the difference in cellular energetics caused by these treatments.

We also found that the order of treatment made a difference in the cytotoxic effect, likely due to the difference in mechanism. We measured viability of MDA-MB-231 cells treated with paclitaxel only for 24 hours, then amiodarone only for 24 hours, and vice versa. We found that paclitaxel followed by amiodarone is significantly more effective than amiodarone followed by paclitaxel at decreasing TNBC cell viability (Fig. 6g). This may suggest that cells previously treated with paclitaxel are vulnerable to the effects of amiodarone, but not the reverse, and provides useful information for designing a treatment regimen for TNBC patients.

## Discussion

We have found that electroceutical drugs that target V_mem_ can augment the effects of standard-of-care chemotherapy drugs for TNBC, offering novel strategies to improve outcomes for TNBC patients. We show that drugs that depolarize V_mem_ of TNBC cells via inhibition of potassium channels can augment the effects of chemotherapeutic drug paclitaxel on cell death and invasion. V_mem_ depolarization which caused decreased viability, cell death, and decreased invasion, led to significant downregulation of ribosome biogenesis and translation. In our model, V_mem_ depolarization was coupled with mitochondrial membrane potential reduction and a reduction in ATP production, which was not seen in paclitaxel-treated cells, thus targeting TNBC cells through an additional and distinct mechanism. Overall, the data suggest that depolarization of V_mem_ leads to a collapse of the mitochondrial membrane potential and reduced electron transport chain activity, resulting in low intracellular ATP levels and downregulation of energetically expensive processes, notably ribosome biogenesis and translation. These data shed light on the mechanisms of depolarization-induced cytotoxicity, identifying a novel vulnerability of tumor cells that can be targeted to improve response to standard of care chemotherapy treatments.

Here we provide evidence of a relationship between V_mem_ and the mitochondria. In our model, we see ΔΨ_M_ reduction in response to plasma membrane depolarization. The relationship between ΔΨ_M_ and V_mem_ is not well studied. One study showed in glioma cells that that intracellular [K+] impacts pH of the mitochondrial matrix, which can subsequently affects mitochondrial function[37]. However, deeper characterization of the intracellular ionic environment in cells with varying V_mem_ may elucidate the steps connecting the causative relationship between V_mem_ and metabolism. Our data does add to a growing body of evidence that V_mem_ impacts metabolism in cancer cells. The “Warburg effect”, which describes a preference for glycolysis, is a known hallmark of cancer[46]. It has been shown that this metabolic state is correlated with net negative surface charge in cancer cells, proposed to be a side effect of increased lactate production[47], although the exact mechanism by which this occurs is not well known. Furthermore, Na_v_1.5 has been shown to increase ATP demand and glycolysis in breast cancer cells, likely by upregulating activity of the Na^+^/K^+^ ATPase, but these effects were not shown to be mediated by changes in V_mem_[48]. A causal link from metabolism to V_mem_ has been demonstrated as activation of plasma membrane metabolic sensors that signal to mitochondria such as AMPK have been shown to modulate V_mem_[49]. Meanwhile, the activity of transporters involved in nutrient uptake, including glucose and amino acid transporters, is directly influenced by ion gradients maintained by V_mem_, demonstrated with inhibition of Na^+^/K^+^-ATPase pumps which inhibited glycolytic flux in human breast cancer cell lines[50]. More studies are needed to better dissect the relationship between between V_mem_ and cell metabolism, and specifically mitochondrial function.

From a clinical perspective, V_mem_-targeting electroceuticals, which reprogram metabolism in cancer cells, offer a promising complimentary treatment to chemotherapy. Metabolic reprogramming is a signature of chemoresistant cancer cells[51]. TNBC cells that survive treatment with doxorubicin and cyclophosphamide undergo a reversible metabolic adaptation that results in greater dependence on oxidative phosphorylation, and treatment with a mitochondrial complex I inhibitor is effective in preventing tumor regrowth[52]. Multiple studies have demonstrated that targeting metabolism can be effective against chemoresistant populations, however, toxicity of traditional mitochondria-targeting drugs limits this application[53-56]. By approaching cancer cell metabolism from a bioelectric perspective and leveraging vulnerabilities conferred by their bioelectric properties, we open the door to repurposing a wide range of FDA-approved, minimally toxic drugs that achieve similar effects. In conclusion, we have demonstrated the potential for combining depolarizing electroceuticals with paclitaxel to further reduce tumor growth and invasion in TNBC cells, which occurs through metabolic reprogramming that induces cell-cycle arrest and activates apoptosis in a mechanism distinct from that of paclitaxel. These findings reveal novel roles of the membrane potential in cancer and suggest an avenue by which targeting bioelectricity can improve TNBC treatment and combat chemoresistance.

## Methods

### Cell Culture

MDA-MB-231, MDA-MB-468, and SUM159 cells were obtained from American Type Cell Collection (ATCC). Cells were cultured in Dulbecco’s modified Eagle’s medium (DMEM) (Corning, 10-013-CV) with 10% fetal bovine serum and 1% penicillin-streptomycin-glutamine. Cells were used between passages 1-20. Cells were monitored for mycoplasma contamination every 2-3 months by polymerase chain reaction (PCR) using the Universal Mycoplasma Detection Kit (ATCC, 30-1012K^TM^). All cells used in this study were mycoplasma negative.

### Plasmids and Lentiviral transfection

Viruses were produced as described previously[57]. For transfection, 1µg of constructs expressing human ion channel coding proteins GFP, Kv1.5-T2A-his-EGFP, or Kir2.1-Y242F-EGFP were used. For each construct, HEK293T cells at a confluency of 80% were used to transfect for virus production. Construct were mixed with 0.1µg VSVG, 0.1µg rev, 0.4µg gag/pol along with 6µL TransIT-Lenti Transfection reagent (Mirus Bio^TM^, MIR6603) in 100µL Opti-MEM (Thermo Fisher, 31985070). Transfection solutions were added dropwise to wells containing 1800µL complete media without antibiotic and incubated at 37°^C^ overnight. Transfection media was replaced with DMEM containing 1% Pen/Strep the following day. Two days post-transfection media containing virus was collected and stored at -80°^C^, collection was repeated on the following day and the total viruses collected was combined. To transduce cells, MDA-MB-231 or MDA-MB-468 cells were seeded in six well plates at 300,000 cells/well in 3 mL DMEM containing 10µg/mL polybrene and virus. Plates were incubated at 37°^C^, and media was changed after 16 hours. Transduced cells were sorted by FACS (Thermo Fisher, Bigfoot) and gated on eGFP-derived green fluorescence.

### Presto Blue Viability Assay

Cell viability was measured using PrestoBlue^TM^ Viability Reagent (Invitrogen, A13262) according to manufacturer’s instructions. Cells were seeded at 5,000 cells/well in 96 well plates and allowed to adhere overnight. Cells were treated with vehicle or drug combinations and incubated for 72 hours. The media was replaced with PrestoBlue^TM^ reagent mixed in complete media at a 1:10 ratio, and cells were incubated for 37°^C^ in the dark for 30 minutes. Media-only wells were included for background subtraction. Fluorescence at 560/590 (ex/em) was measured using a fluorescence plate reader (Molecular Devices, Spectramax M3).

### Cell Titer Glo Viability Assay

Cell viability and cellular ATP levels were measured using CellTiter-Glo 2.0 Cell Viability Assay (Promega, G9241) according to manufacturer’s instructions. Cells were seeded at 10,000 cells/well in an opaque white 96 well plate and allowed to adhere overnight. Cells were treated with vehicle or drug combinations and incubated for 24, 48, or 72 hours. 100µL CellTiter-Glo reagent was added to wells and incubated for 37°^C^ in the dark for 10 minutes. Media only controls were included for background subtracted. Luminescence was measured using a luminescence plate reader (Molecular Devices, Spectramax M3).

### Synergy Score Calculations

Synergy scores for potassium channel activators/inhibitors with chemotherapy agents were calculated using the online synergy score calculator Synergyfinder Plus. Viability data of cells treated with three doses of KCNi combined with 4 doses of chemotherapy was uploaded as a table, and Highest Single Agent (HSA) synergy scores were calculated. The average score across all dose combinations per block was plotted.

### DiBAC4(3) Measurement of Membrane Potential

Relative membrane potential of cells was measured using DiBAC4(3) (Bis-(1,3-Dibutylbarbituric Acid)Trimethine Oxonol) (Invitrogen, B438). Cells were seeded at 5,000 cells/well in 96 well plates and allowed to adhere overnight. Cells were treated with vehicle or drug combinations for 24 hours. Cells were washed once with Fluorobrite^TM^ DMEM then incubated in 1µM DiBAC in Fluorobrite^TM^ DMEM for 30 minutes. Cells were then imaged on GFP (488 nm) channel using a fluorescence microscope (Keyence BZ-X710). Relative mean DiBAC intensity per cell was quantified using CellProfiler software.

### Annexin V Measurement of Apoptosis

Apoptosis was measured using eBioscience™ Annexin V Apoptosis Detection Kit FITC (Invitrogen, 88-8005-74) according to manufacturer’s instructions. Cells were seeded at 30% confluency in tissue culture dishes, allowed to adhere overnight, and treated with vehicle or drug combinations for 24 hours. Cells were harvested and washed once in PBS, then resuspended in 1X binding buffer at 1-5 x 10^6^ cells/mL. 5µL of FITC-conjugated Annexin V was added to 100µL of cell suspension and incubated for 15 minutes in the dark at room temperature. Cells were then washed once more with 1X binding buffer and resuspended in 200µL of 1X binding buffer. 5µL Propidium Iodide Staining Solution was added and samples were incubated for 15 minutes in the dark at room temperature. Green-B (Annexin V) and Red-B (Propidium Iodide) Fluorescence of 20,000 events per condition was measured using Flow Cytometry (Cytek Guava Easycyte HT) and analyzed using Floreada.io online software. Unstained, Annexin V-free, Propidium Iodide-free negative controls were used for gating setup.

### Cell Cycle Analysis

Cell cycle stage distribution was measured using propidium iodide staining and flow cytometry. Cells were seeded at 30% confluency in tissue culture dishes, allowed to adhere overnight, and treated with vehicle or drug combinations for 24 hours. Cells were harvested, washed once with PBS, and resuspended in 500µL PBS at 3-6 x 10^6^ cells/mL in a 15 mL Falcon tube. Cells were fixed by adding 5 mL ice-cold 70% ethanol dropwise with simultaneous vortexing and incubated for 1 hour at 4°^C^. Cells were then washed twice in PBS and resuspended in 1 mL propidium iodide staining solution containing 3.8mM sodium citrate and 50µg/mL propidium iodide (Invitrogen, P21493) in PBS. 50 µL of 10µg/mL RNase A (Thermo Scientific, EN0531) was added. Red-B Fluorescence of 20,000 events per condition was measured using Flow Cytometry (Cytek Guava Easycyte HT) and analyzed using Floreada.io online software.

### 3D Single-Cell Invasion Assay

Cells were resuspended in full media (200,000 cells/mL) with 1µg/mL Collagen I (Corning^TM^, CB-40236), 10mM NaOH, 7.5% 10x DMEM, and 50% DMEM and 150µL was added to the well centers of 24 well glass bottom plates. Plates were incubated at 37°^C^ for 1 hour, then 300µL drug solutions suspended in DMEM were added to wells. Plates were incubated for another 4 hours before imaging. 200µm Z-stack images of cells were captured every 15 minutes for 16 hours using a fluorescence microscope (Keyence BZ-X710). Cells were then tracked using VW-9000 Video Editing/Analysis software, and invasion speed and persistence were calculated using a custom MATLAB script.

### JC-10 Measurement of Mitochondrial Membrane Potential (ΔΨ_M_)

Mitochondrial membrane potential (ΔΨ_M_) was measured using Cell Meter^TM^ JC-10 Mitochondrion Membrane Potential Assay Kit (AAT Bioquest, 22800) according to manufacturer’s instructions. Cells were seeded at 20,000 cells/well in 96 well plates and allowed to adhere overnight. Cells were then treated with vehicle or drug combinations. 50 minutes prior to the time point, 50µL JC-10 working solution (1:100 component A: component B) was added to wells and cells were incubated at 37°^C^ in the dark for 45 minutes. 50µL component C was then added to wells, and plates were incubated for another 5 minutes. Fluorescence at 490/525 ex/em and 540/590 ex/em was measured using a fluorescence plate reader (Molecular Devices, Spectramax M3). Media-only wells were included for background subtraction and the ratio of 525/590 fluorescence was calculated for each well.

### Immunofluorescence

Cells were seeded at 5,000 cells/well in a 96 well plate and allowed to adhere overnight. Cells were treated with vehicle or drug combinations and incubated at 37°^C^ for 24 hours. Cells were washed once with PBS, fixed with 4% paraformaldehyde in PBS for 15 minutes at room temperature, then washed three times with PBS. Cells were permeabilized with 0.2% Triton X-100 in PBS for 15 minutes at room temperature. Cells were then washed twice with PBS-T (0.5% Tween 20) and blocked for 30 minutes at room temperature with 10% normal donkey serum in PBS-T. Cells were incubated overnight at 4°^C^ in rabbit Ki67 (abcam AB15580, 1:1000) primary antibody diluted in PBS-T with 10% normal donkey serum. Cells were washed three times in PBS-T then incubated with secondary antibody solution with 10% normal donkey serum in PBS-T at the following concentrations: donkey anti-rabbit 488 (Jackson Immunoresearch 711-545-152, 1:1000), DAPI (Thermo Scientific^TM^ 62248, 1:1000). Cells were washed three times with PBS-T and imaged on a fluorescence microscope (Keyence BZ-X710). Images were analyzed using ImageJ software.

### RNA-sequencing and analysis

Cells were seeded at 300,000 cells/well in 6 well plates and allowed to adhere overnight. Cells were treated with vehicle or drug combinations and incubated at 37°^C^ for 24 hours. RNA was collected using Direct-zol RNA miniprep Plus kit (Zymo Research, R2071) and quality was assessed via Nanodrop (Thermo Fisher Scientific, Nanodrop 2000). Library preparation was performed by Tufts University Genomics Core using the TruSeq stranded mRNA kit (Illumina, 20,020,594). Samples were run on an Illumina Novaseq X platform at a depth of ∼100 million paired-end 100 base pair reads to allow for transcript quantification. Quality control of raw read was performed using FastQC[58] and adaptor trimming and read filtering was done using Trimmomatic[59] with standard settings. Reads were mapped to the reference human genome (assembly GRCh38) with STAR[60]. Mapped reads were counted using the Subread package[61]. Differential gene expression analysis was performed using DESeq2 package in R, genes with less than 10 total counts were filtered, with a fold-change threshold of 1 and p ≤ 0.05. Pathway enrichment analysis was performed using Gene Set Enrichment Analysis (GSEA). Raw reads and processed data files were uploaded to the Gene Expression Omnibus (GEO) under accession code GSE360960.

## Supplemental materials

**Figure S1.**
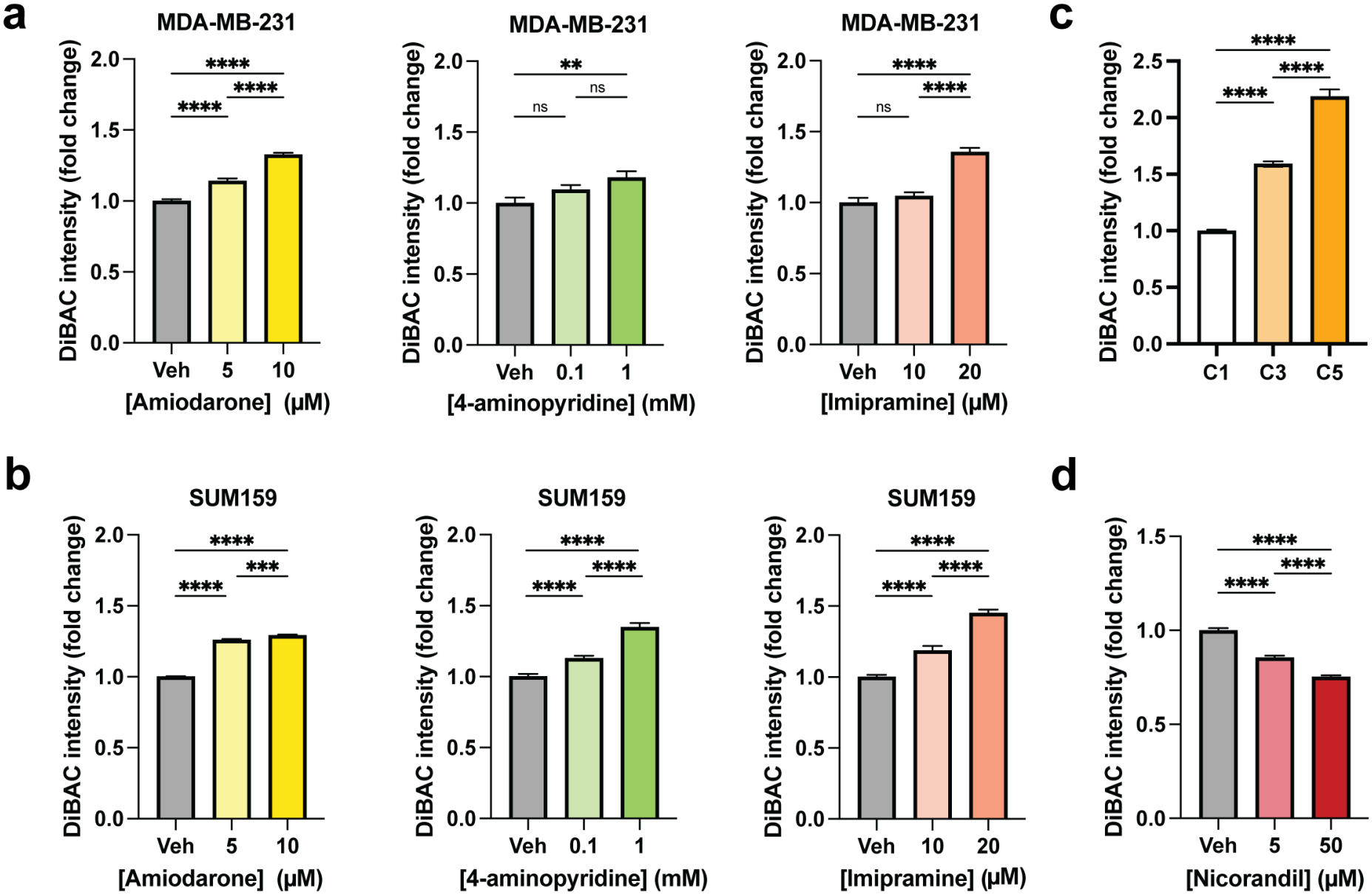
DiBAC intensity per cell area of (A) MDA-MB-231 and (B) SUM159 cells treated with amiodarone, 4-aminopyridine, imipramine. (n ≥ 88 cells/group for statistical analysis). (C) DiBAC intensity per cell area of MDA-MB-231 cells treated with C1, C3, and C5. (n ≥ 100 cells/group for statistical analysis). (D) DiBAC intensity per cell area of MDA-MB-231 cells treated with nicorandil (n ≥ 100 cells/group for statistical analysis.) Data are represented as mean ± SEM. Significance was determined using a one-way ANOVA with Šídák’s multiple comparisons test (*p < 0.05, **p < 0.01, ***p < 0.001, ****p < 0.0001).

**Figure S2.**
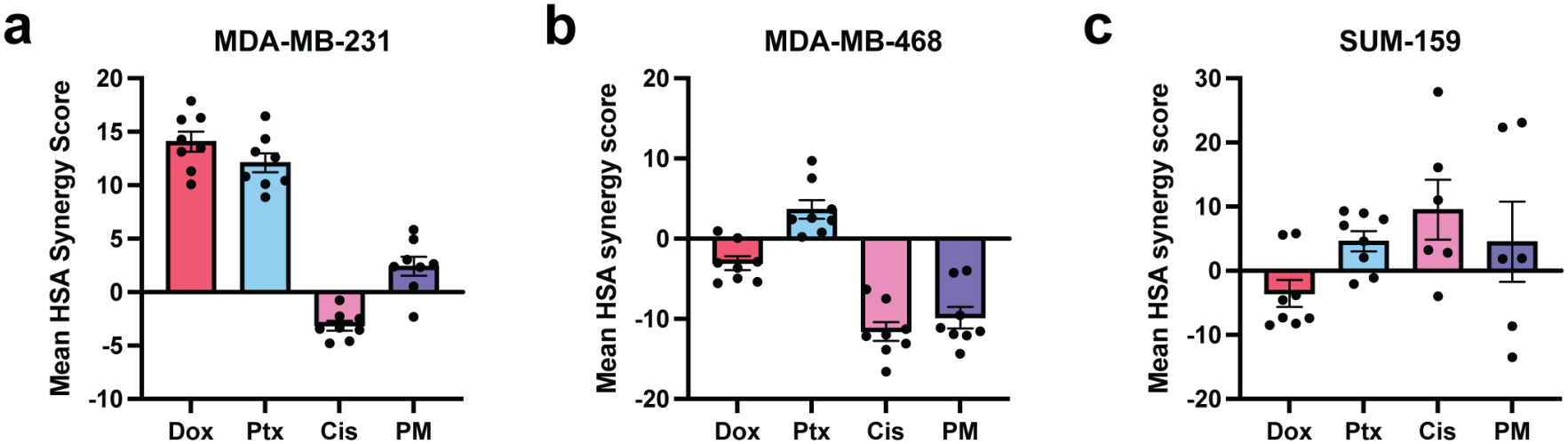
Mean HSA synergy scores across 6 dose combinations of amiodarone and doxorubicin (Dox), paclitaxel (Ptx), cisplatin (Cis), or phosphoramide mustard (PM) in (A) MDA-MB-231, (B) MDA-MB-468, and (C) SUM-159. Data are pooled from 6 biological replicates and represented as mean ± SEM.

**Figure S3.**
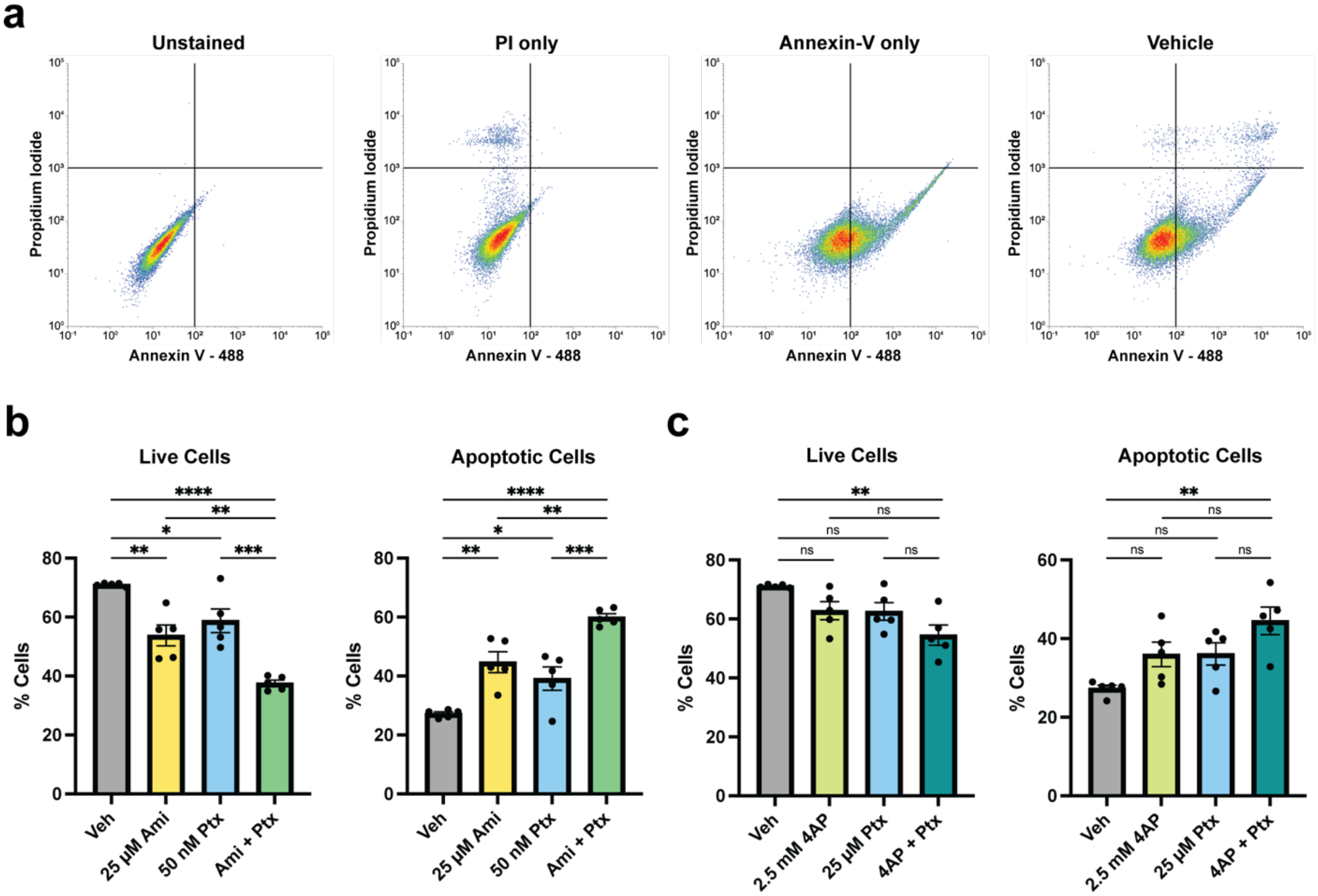
(A) Representative flow cytometry plots for gating annexin-V and propidium iodide positive cells using negative controls. (B) Percentage of live and apoptotic SUM-159 cells treated with amiodarone, paclitaxel, combination treatment, or vehicle and (C) percentage of live and apoptotic MDA-MB-231 cells treated with 4AP, paclitaxel, combination treatment, or vehicle measured with annexin-V and propidium iodide staining followed by flow cytometry. (n = 5 biological replicates per condition for statistical analysis). Data are represented as mean ± SEM. Significance was determined using a one-way ANOVA with Šídák’s multiple comparisons test (*p < 0.05, **p < 0.01, ***p < 0.001, ****p < 0.0001).

**Figure S4.**
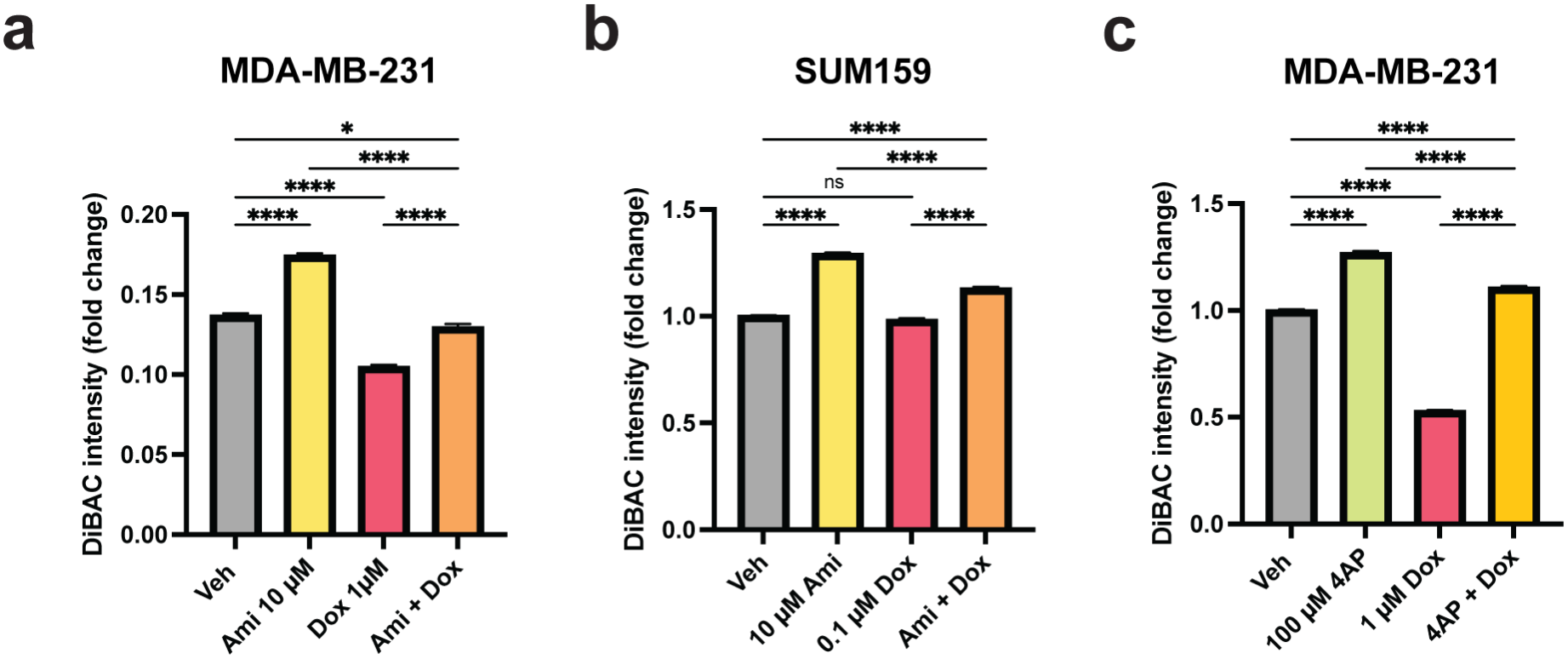
DiBAC intensity per cell area of (A) MDA-MB-231 and (B) SUM-159 cells treated with amiodarone, doxorubicin, combination treatment, or vehicle (n ≥ 100 cells/group for statistical analysis). (C) DiBAC intensity per cell area of MDA-MB-231 cells treated with 4-aminopyridine, doxorubicin, combination treatment, or vehicle (n ≥ 100 cells/group for statistical analysis). Data are represented as mean ± SEM. Significance was determined using a one-way ANOVA with Šídák’s multiple comparisons test (*p < 0.05, **p < 0.01, ***p < 0.001, ****p < 0.0001).

**Figure S5.**
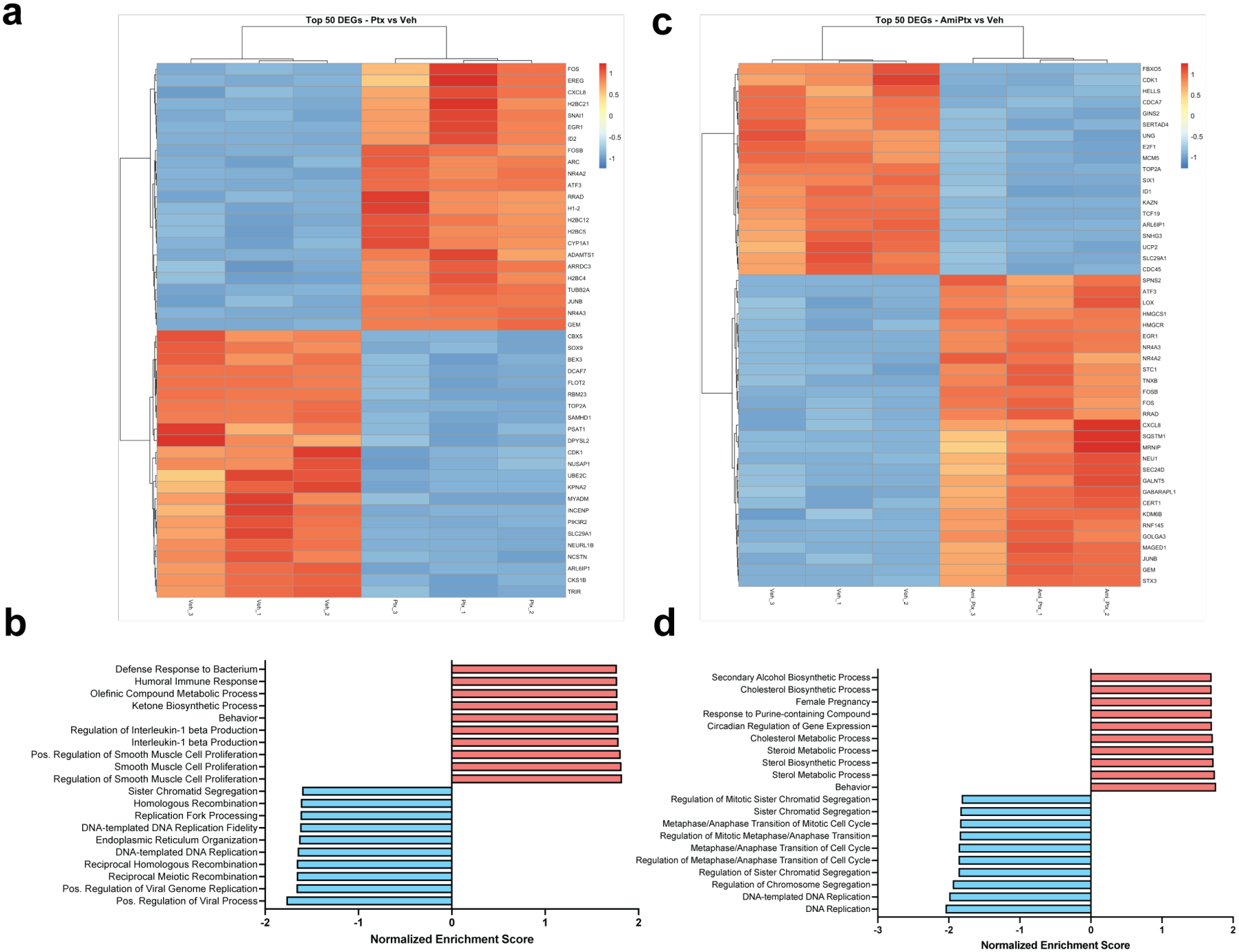
(A) Heatmap of top 50 dysregulated genes and (B) GSEA top 10 upregulated and downregulated pathways of MDA-MB-231 cells treated with paclitaxel compared with vehicle. (C) Heatmap of top 50 dysregulated genes and (D) GSEA top 10 upregulated and downregulated pathways of MDA-MB-231 cells treated with amiodarone-paclitaxel cotreatment compared with vehicle.

**Figure S6.**
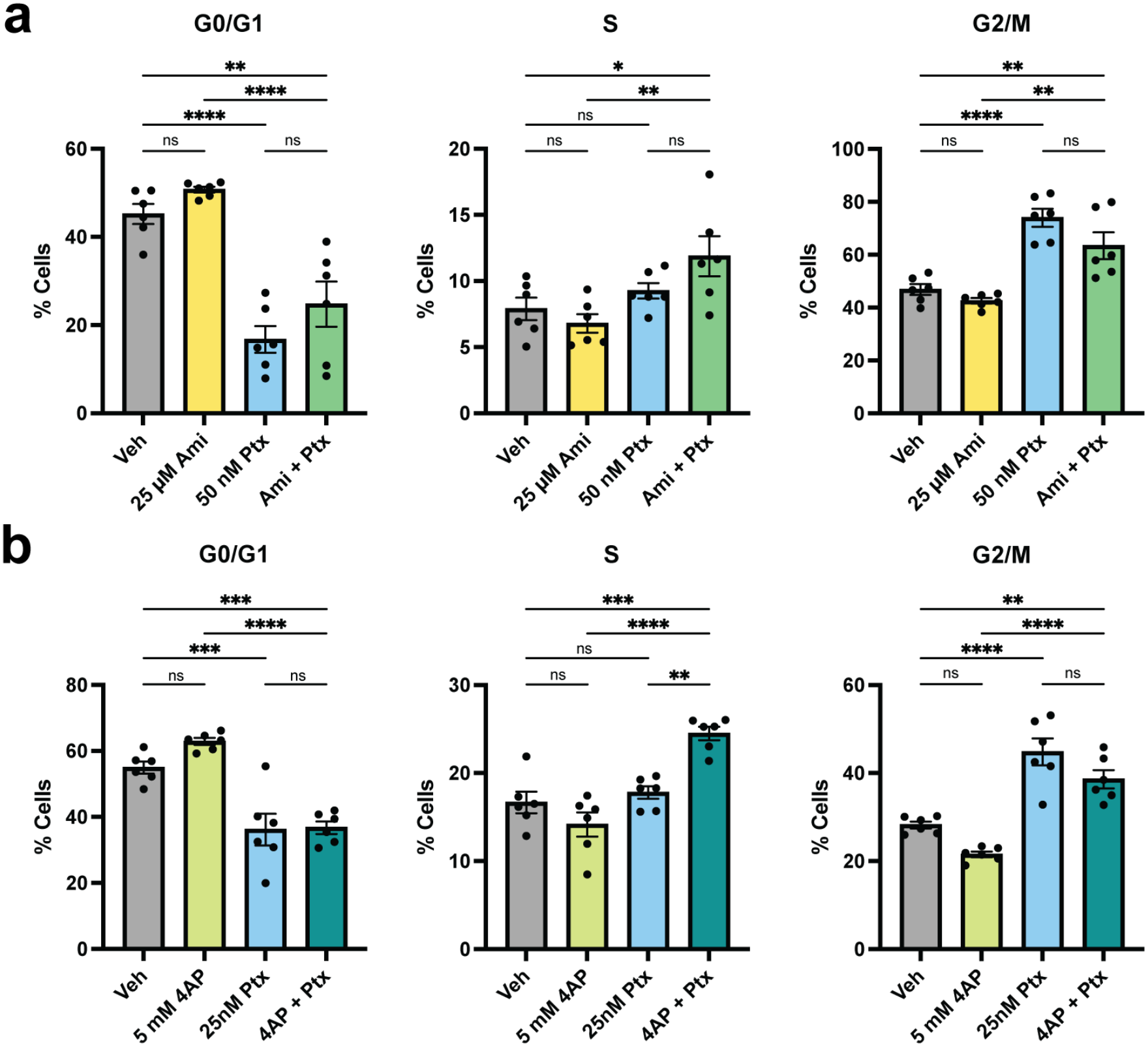
Percentage of (A) SUM-159 cells treated with amiodarone, paclitaxel, combination treatment, or vehicle and (B) MDA-MB-231 cells treated with 4-aminopyridine, paclitaxel, combination treatment, or vehicle in G0/G1, S, and G2/M phase determined by propidium iodide staining (n = 6 biological replicates for statistical analysis). Data are represented as mean ± SEM. Significance was determined using a one-way ANOVA with Šídák’s multiple comparisons test (*p < 0.05, **p < 0.01, ***p < 0.001, ****p < 0.0001).

**Figure S7.**
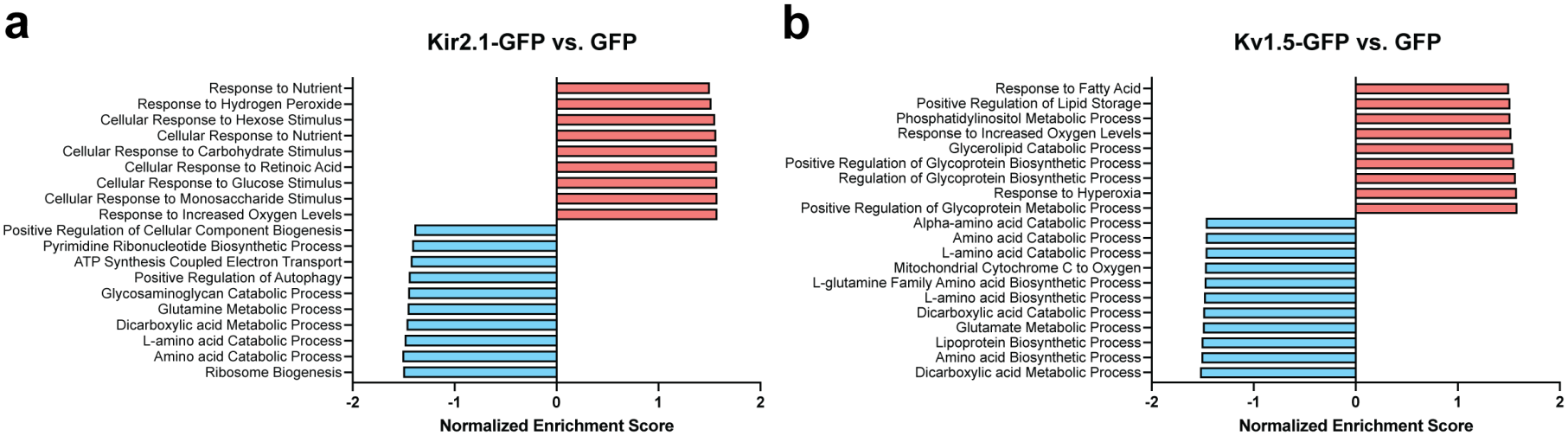
Top 10 upregulated and downregulated genes from GSEA of (A) Kir2.1-GFP overexpressing cells compared with GFP control and (B) Kv1.5-GFP overexpressing cells compared with GFP (GEO: GSE171150).

